# Pasteurized *Akkermansia muciniphila* does not prevent carcinogenesis in L2-IL1B mouse model of Gastroesophageal Adenocarcinoma and highlights the challenges for microbiome-based cancer prevention

**DOI:** 10.64898/2026.11.26.769534

**Authors:** Andrea Proaño-Vasco, Ida Marlen Sieroslawski, Martin Borgmann, Anneleen Segers, Céline Ritzkowski, Alexander Kuznetsov, Lisa Niedermeier, Matthias Reinscheid, Sophia Eichner, Julia Strangmann, Robert Thimme, Timothy C. Wang, Bärbel Stecher, Willem M. de Vos, Michael Quante

## Abstract

In the L2-IL1B mouse model of gastroesophageal adenocarcinoma (GEAC), we previously showed that a diet rich in fats or sugars accelerates carcinogenesis. In L2-IL1B mice fed a high-fructose diet, we observed time-dependent disease progression coinciding with a notable decline in the abundance of the gut symbiont *Akkermansia muciniphila*. As *A. muciniphila* is widely recognized for its beneficial effects on host health, also in pasteurized form as a postbiotic, we hypothesized that its supplementation might prevent GEAC carcinogenesis.

Here we evaluated the supplementation of lyophilized, pasteurized *A. muciniphila* as a preventive strategy to mitigate GEAC-carcinogenesis in the L2-IL1B mouse model that takes over half a year to develop. To circumvent the invasiveness of long-term oral gavaging multiple times per week, we first tested the feasibility to administer pasteurized *A muciniphila* in the drinking water (H_2_O+*A.muc.*) for a short period of time. Subsequently, L2-IL1B-mice were fed either a control (CD) or high-fat diet (HFD), and additionally received H_2_O+*A.muc.* for a period of 2-8 months. Mice were then evaluated for tumor burden, tissue phenotype, immune cell infiltration, and microbiota composition.

Our findings show that long-term administration of H_2_O+*A.muc.* neither alters the composition of the gut microbiota, nor mitigates GEAC-carcinogenesis. However, while our feasibility experiment was successful, we encountered a number of experimental issues in the long-term administration approach that we acknowledged retrospectively. First, the sterile administration of H_2_O+*A.muc.* was compromised as we observed an enrichment of undesired bacteria in the drinking water. Second, the administration of H_2_O+*A.muc.* did not increase the fecal level of *Akkermansia* DNA, contrary to our expectation. Finally, these experiments were conducted in a different mouse facility to that used in previous studies.

While these preclinical trials did not yield positive results, our data underscore the importance of accounting for baseline microbial composition, environmental influences, and colonization dynamics when evaluating the efficacy of pro- and postbiotics as preventive or therapeutic agents in cancer.

## Introduction

Gastroesophageal adenocarcinoma (GEAC) is a malignancy of the gastroesophageal junction (GEJ) prevalent in high-income countries. It mainly affects men and has a poor prognosis, particularly in older patients^1^. GEAC is associated with the metaplastic lesion Barrett’s Esophagus (BE), as well as with western dietary habits and obesity^2^. Diet and obesity-related shifts in the microbiota influence cancer risk, highlighting the potential of dietary interventions to modify the microbial composition in the gut, and improve health outcomes.

The gut microbiota is a fundamental regulator of host metabolism and homeostasis. It supports digestion, nutrient processing, and metabolite production^3–6^. While microbial diversity is generally linked to health, disturbances in the microbial composition are associated with chronic disease and reduced treatment efficacy^7^. The effect of the gut microbiota on health and disease extends beyond the intestine, as microbial communities and their metabolites can affect cancer development in distant organs^5^. Evidence from genetically predisposed mouse models of cancer show that disease progression differs when comparing mice kept under germ-free conditions with mice kept under standard pathogen-free conditions (SPF). Indeed, in the mouse model of BE and GEAC (L2-IL1B)^8^, germ-free conditions prevented GEAC-development, emphasizing the contribution of the gut microbiota to carcinogenesis outside the gut^9^.

Dietary habits, including the consumption of prebiotics and probiotics, influence the composition and activity of the gut microbiota. Prebiotics are nondigestible food components that can be metabolized by gut bacteria and thus, stimulate their growth and/or activity. Probiotics are live microorganisms that support host health, provided they are administered in adequate amounts. Probiotics can colonize the gut and help restoring its microbial balance. The concept of postbiotics was introduced in the early 2010s^10^ and recently described as a preparation of inanimate microorganisms and/or their components that confers a health benefit on the host^11^

*Akkermansia muciniphila* is a mucin-degrading bacterium that constitute up to 5% of the intestinal microbiota of healthy subjects^12^. Reduced abundance of *Akkermansia spp.* in obesity and type 2 diabetes has found to be associated with impaired metabolic health. In mice, *A. muciniphila* can normalize and even reverse high-fat-induced metabolic dysfunction^12^. Plovier et al., 2016 showed that *A. muciniphila* grown in synthetic medium and subsequently administered to mice either as live bacteria or after pasteurization safely prevented obesity and related metabolic complications^13^. Moreover, Depommier et al., 2019 demonstrated in a single-center pilot trial that daily oral supplementation with live or pasteurized *A. muciniphila* for three months is safe, well-tolerated, and improves metabolic parameters in overweight or obese insulin-resistant adults^14^. These beneficial effects of administering pasteurized *A. muciniphila* were extended in recent studies where improvement of glycemia, body composition and weight maintenance were demonstrated in obese subjects with most pronounced effects in subjects with low baseline gut levels of *Akkermansia* spp.^15,16^. In addition, *A. muciniphila* has been described as having an immunomodulatory and anti-inflammatory potential^17,18^. A key component of its activity is the outer membrane Amuc_1100, which engages TLR2 signaling and exerts anti-inflammatory effects even in the pasteurized form^13,18^. Furthermore, *A. muciniphila* contributes to short chain fatty acids (SCFAs) production^19,20^, further supporting its role in maintaining intestinal homeostasis. The therapeutic potential of *A. muciniphila* has been demonstrated in several disease-specific models. In murine studies, its supplementation reduced tumor burden in colorectal cancer, ameliorated colitis and colitis-associated cancer by modulating CD8+ T cell responses^21^, and enhanced barrier function while shifting the composition of the microbiota in ulcerative colitis^22^.

In L2-IL1B mice fed a high fructose diet, *Akkermansia* levels declined during GEAC-progression^23^. Given its health-promoting effects and its ability to improve metabolic responses and restore gut barrier integrity^18^, as well as its proven safety and tolerability in humans^14^, we hypothesized that *A. muciniphila* could help to prevent cancers associated with lifestyle factors. Here, we explored the oral delivery of lyophilized bacteria via drinking water as a less invasive alternative to gavage for long-term intervention studies and investigated whether the supplementation with pasteurized *A. muciniphila* mitigates GEAC-progression in L2-IL1B-mice.

## Results

### Consistent dietary behaviour, body metrics and macroscopic evaluation across all cohorts

L2-IL1B mice were fed a standard chow diet and water *ad libitum* until the start of the dietary treatment with control diet (CD) or high fat diet (HFD) at 8-10 weeks of age. Mice selected for the *A. muciniphila* treatment additionally received drinking water supplemented with pasteurized *A. muciniphila* (10^9^ TFU/mL) from the 4^th^ month of age until endpoint at dissection date. The administration of drinking water containing pasteurized *A. muciniphila* (H_2_O+*A. muc.*) was tested in a week-long pilot experiment and showed that mice drink at least as much H_2_O+*A. muc.* as normal water, and that the fecal content of *A. muciniphila* increases upon administration of H_2_O+*A. muc.* (Figure 1). Food consumption was monitored weekly by measuring the weight of food in selected cages over four weeks. Drinking behaviour was tracked daily by recording the weight of drinking bottles for four days. Apart from increased water intake in mice fed HFD+*A. muc.*, no other differences in dietary behaviour were observed (Figure 2A-B). At the time of dissection, body-, liver- and spleen-weights were recorded. Body and spleen weights were similar across all groups, but liver-to-body ratio was lower in HFD-fed mice compared to CD-fed mice (Figure 2C-E, Supplementary Figure *1*A-B, E-F).

**Figure 1:**
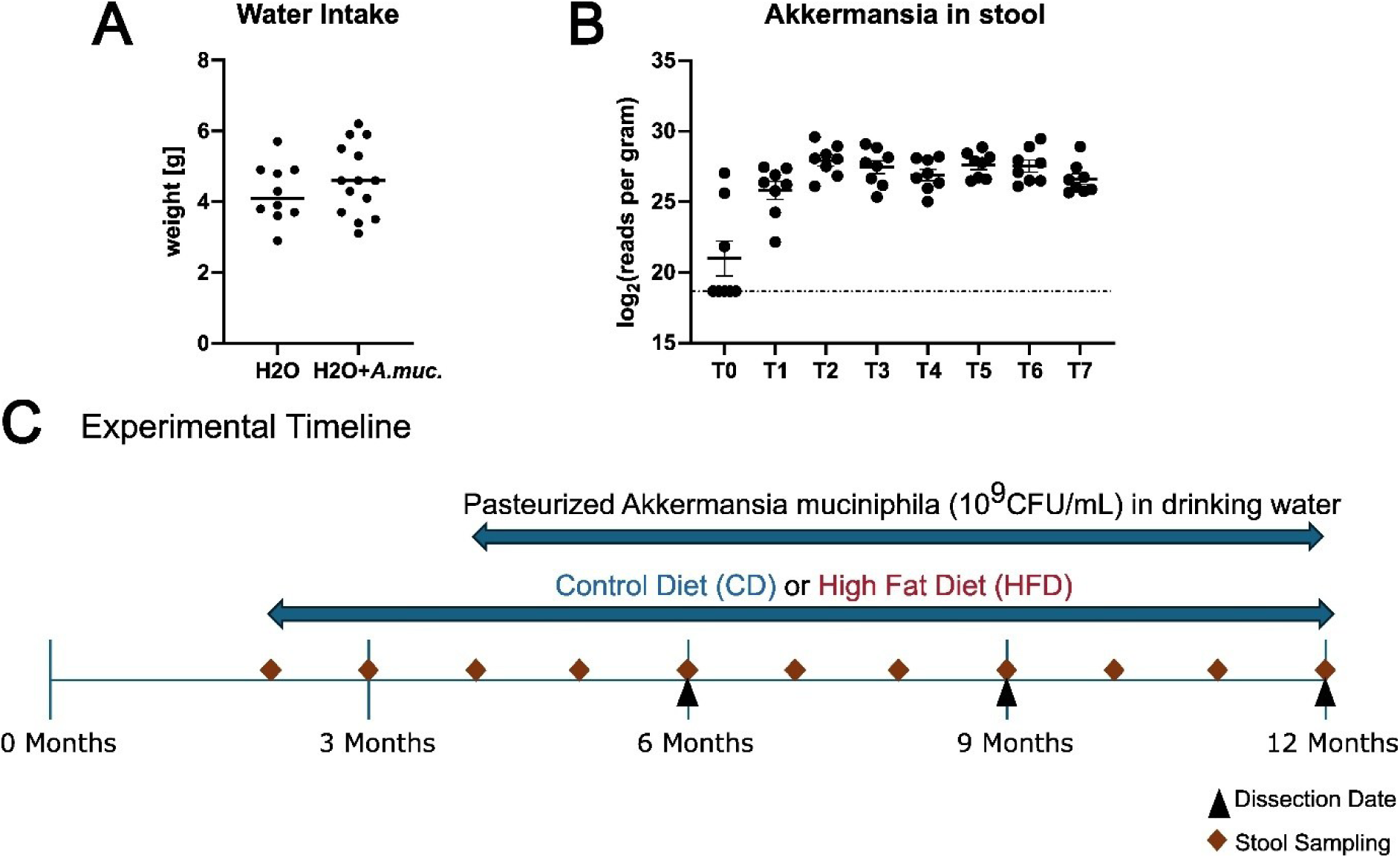
Experimental Setup and Treatment Timeline for *A. muciniphila* supplementation The pilot study aimed to estimate the drinking behaviour as well as the content of *A. muciniphila* in the stool of 8-week-old WT mice. For estimating the daily consumption of normal water, the drinking bottles were weighted daily for one week. For estimating the daily consumption of drinking water containing pasteurized *A. muciniphila (*H_2_O+*A. muc.*), the drinking bottles were weighted the day of preparation and of exchange, and the weight difference was then divided by the number of days in between; Stool samples were collected before the administration of *A. muciniphila* water and then every 3-4 days; (A) Estimation of water intake showed no difference between normal water and H_2_O+*A. muc.*; (B) Estimation of *A muciniphila* content in stool samples showed that *Akkermansia* content increased upon administration of H_2_O+*A. muc*. The dotted line indicates the limit of detection; (C) Mice were initially fed a standard chow diet and water ad libitum until the start of the dietary treatment. At 8-10 weeks of age, mice were randomly assigned to one of the experimental diets: control diet (CD) or high fat diet (HFD). Half of those mice were randomly selected for the *A. muciniphila* treatment and additionally received drinking water supplemented with pasteurized *A. muciniphila* (H_2_O+*A. muc.*, 10^9^ TFU/mL) from the 4^th^ month of age until dissection date at 6, 9 or 12 months of age.

**Figure 2:**
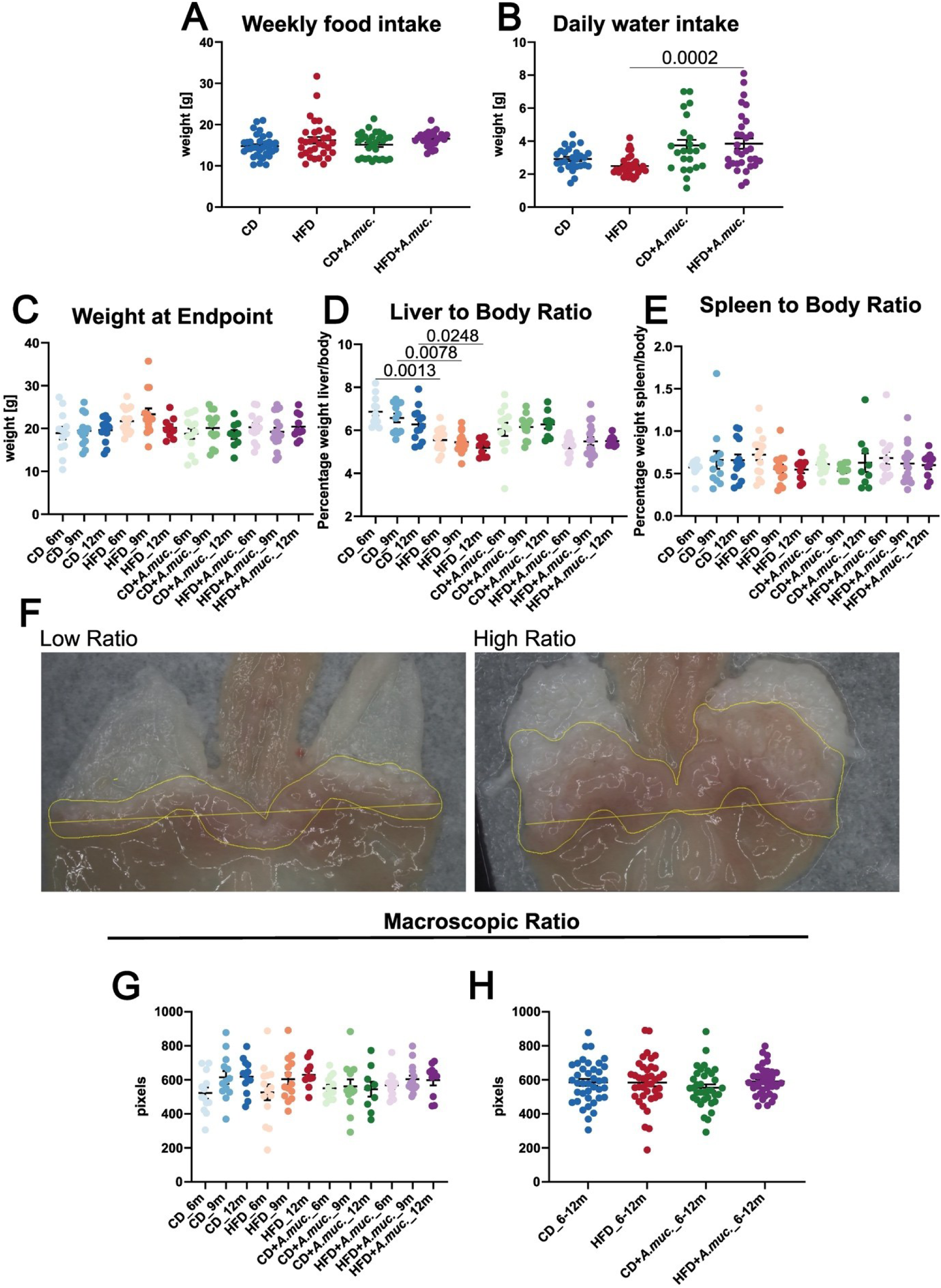
Dietary behaviour and body metrics are consistent across cohorts, while liver-to-body ratio is decreased in HFD groups, and macroscopic ratio at the gastroesophageal junction varies by mouse line. (A-B) Food consumption was assessed weekly by registering the food weight of selected cages for four weeks. Drinking behaviour was assessed in mice from the same cages by daily registration of the weight of the drinking bottle for four days. Besides the increase in water intake in mice fed HFD+*A. muc.* compared to HFD-mice, there was no other difference in dierary behaviour; (C-E) At dissection date, body-, liver- and spleen-weight were registered. (C) There was no difference in body weight between the different cohorts; (D) Liver to Body ratio was decreased in HFD-mice and mice fed HFD+*A. muc.*, compared to CD-mice and mice fed CD+*A. muc.* respectively: CD 6m vs. HFD 6m, p_adj_ = 0.0013; CD 9m vs. HFD 9m, p_adj_ = 0.0078; CD 12m vs. HFD 12m, p_adj_ = 0.0248; CD vs. HFD, p_adj_ <0.0001; CD+*A. muc.* vs. HFD+*A. muc.*, p_adj_ <0.0001; (E) There was no difference in Spleen to Body ratio between the different cohorts. At dissection, the stomach and the esophagus were opened and placed on absorbent paper. Images were captured for macroscopic evaluation; (F-I) The Macroscopic Ratio was determined by dividing the area of the cardia by the diameter of the stomach; (F) Representative images of a low Macroscopic Ratio (left) and a high Macroscopic Ratio (right). (G-H) There was no difference in the Macroscopic Ratio between the different cohorts. Graphs are depicted as Mean ± SEM.

### Administration of drinking water containing pasteurized A. muciniphila did not affect the tumor phenotype

Upon dissection, stomach and esophagus were opened from distal to proximal site. Images were taken and the macroscopic tumor score (MTS) was calculated as the area of the gastroesophageal junction divided by the stomach diameter. No significant differences were observed between cohorts (Figure 2F-H, Supplementary Figure 2A). FFPE-sections of the stomachs were stained to assess different disease parameters (Figure 3A-D, Supplementary Figure *1*G-J).

**Figure 3:**
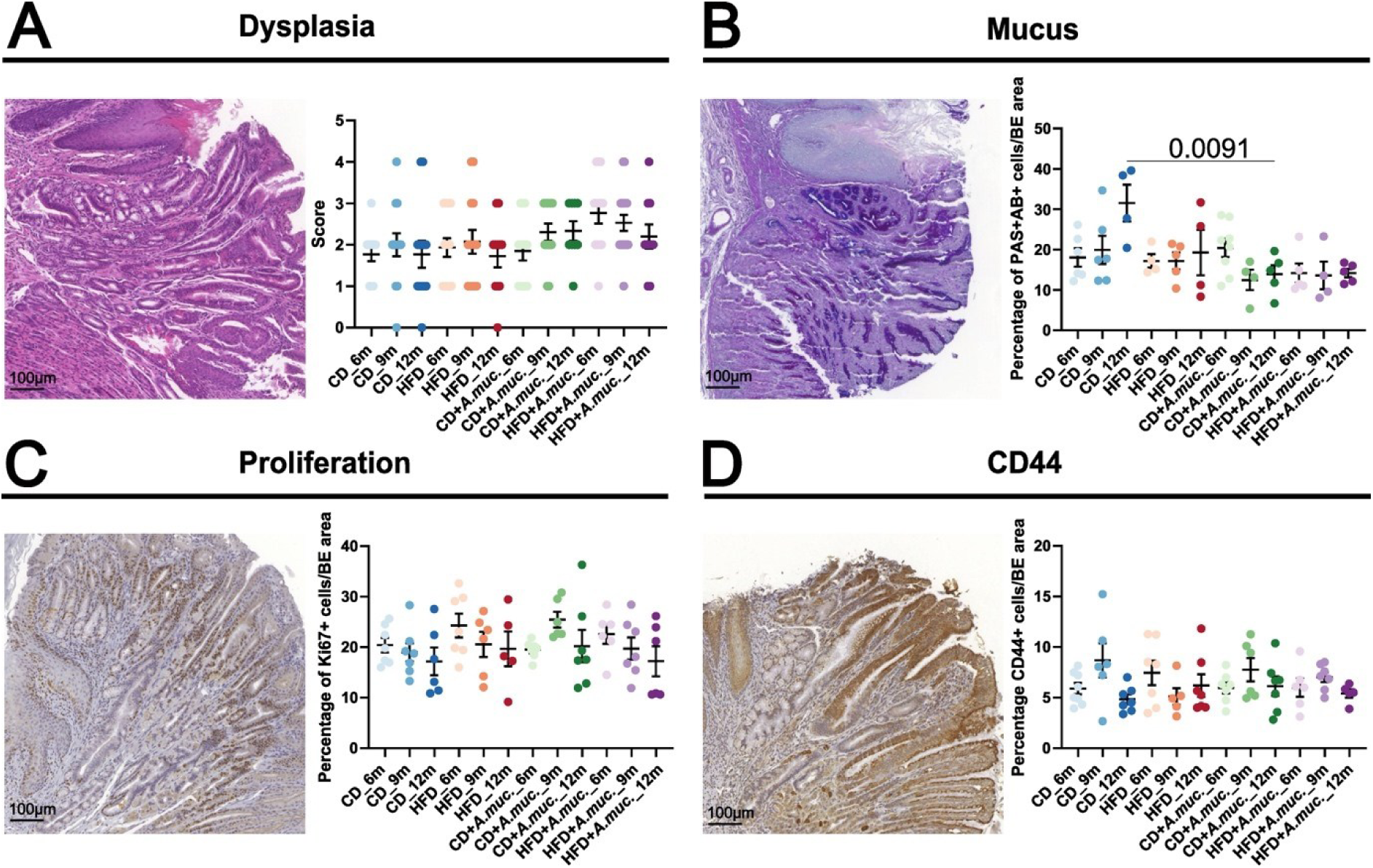
Increased dysplasia and decreased mucus production were observed in *Akkermansia*-treated mice, while no differences in proliferation rate or CD44 expression were found between the cohorts FFPE-sections of the Gastroesophageal Junction were stained for H&E, PAS and AB, as well as for Ki67 and CD44 via IHC; (A-D) Representative images of stained sections from the top to the bottom: H&E, PAS+AB, KI67-IHC, CD44-IHC. (A) Increased dysplasia score in mice fed HFD+*A. muc.*; (B) Decreased mucus production in mice treated with *A. muciniphila* (CD 12m vs. CD*+A. muc.*_12m, p_adj_ = 0.0091); (C-D) No difference in proliferation rate and CD44 expression between the different cohorts.

Mice that were given drinking water containing pasteurized *A. muciniphila*, particularly HFD-mice, showed higher dysplasia scores and reduced mucus production at the GEJ (Figure 3A-B). In contrast to earlier studies^9,23^, we used two independently re-derived batches of the L2-IL1B mouse model. These two sublines are genetically identical but were rederived under different microbiome conditions before transfer to the Freiburg facility. Notably, only L2-IL1B-3020 mice reproduced the previously reported phenotype of absent weight gain and increased dysplasia under HFD^9^ (Supplementary Figure 1C-D, Supplementary Figure 2B-C), indicating a line-specific response to HFD. No differences were observed in neither the proliferation rate nor the CD44-ratio between the different cohorts (Figure 3C-D, Supplementary Figure 2I-J).

We assessed the infiltration of neutrophils, macrophages, T helper cells and cytotoxic T cells in cardia-, spleen-, cecum- and colon-tissue via Flow Cytometry. No diet- or treatment related immune phenotype was observed in any of the tissues (Figure 4 and Supplementary Figure 3).

**Figure 4:**
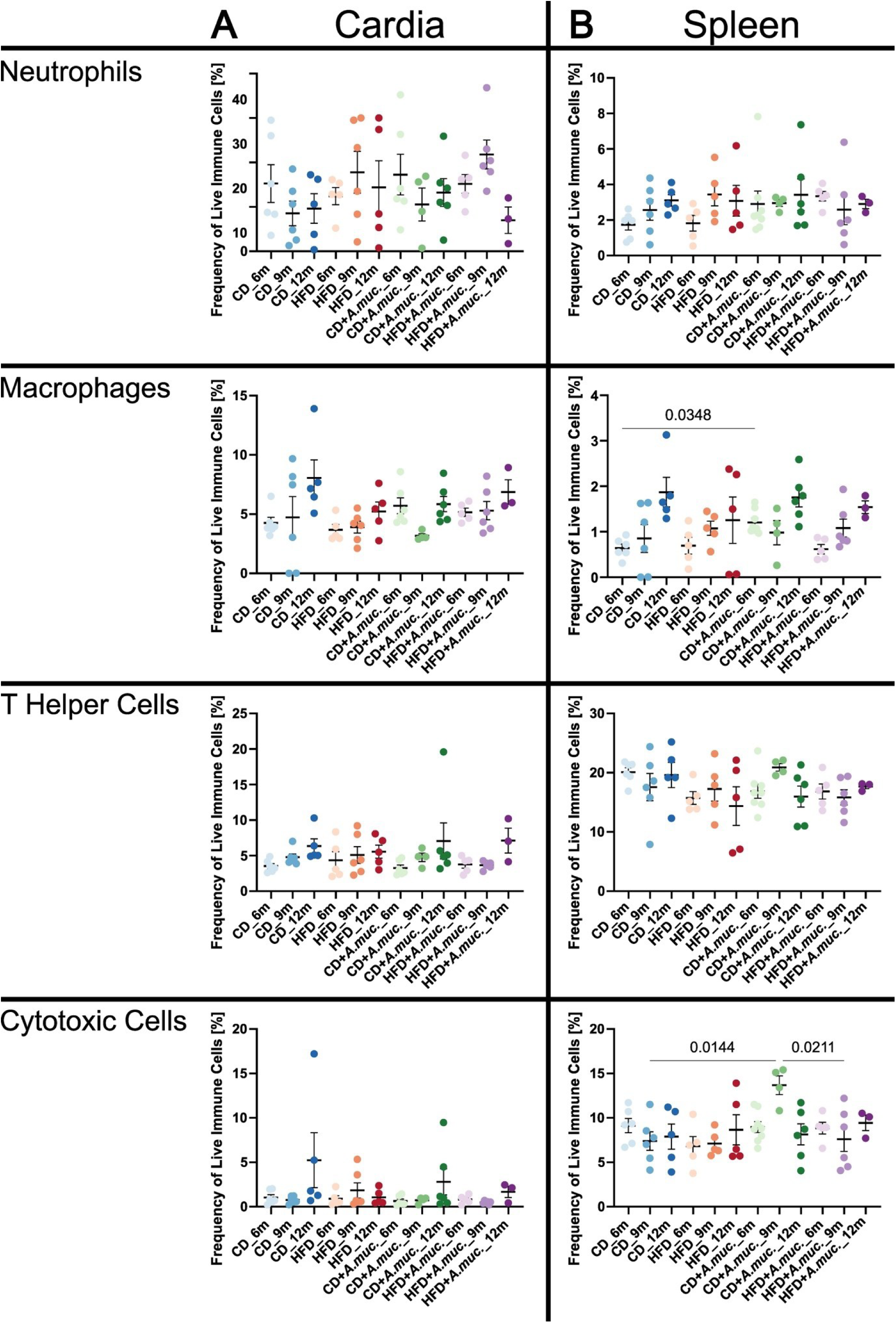
Assessment of immune phenotype in the cardia and spleen did not show any dietary or treatment-related tendency. Frequency of live immune cells was assessed via Flow Cytometry. (A) In the cardia and (B) the spleen, there was no dietary or treatment related infiltration of immune cells; (B) The frequency of live macrophages was significantly higher in 6m-mice fed CD+*A. muc.* compared to 6m-mice fed CD (p_adj_ = 0.0348). The frequency of live cytotoxic T cells in 9m-mice fed CD+*A. muc.* was significantly higher compared to 9m-mice fed CD (p_adj_ = 0.0144) and 9m-mice fed HFD+*A. muc.* (p_adj_ = 0.0211). n(CD_6m) =6, n(CD_9m) =6, n(CD_12m) =5, n(HFD_6m) =5, n(HFD_9m) =6, n(HFD_12m) =3, n(CD+*A. muc.*_6m) =6, n(CD+*A. muc*._9m) =4, n(CD+*A. muc*._12m) =6, n(HFD+*A. muc*._6m) =5, n(HFD+*A. muc*._9m) =6, n(HFD_12m+Akk) =3. Graphs are depicted as Mean ± SEM.

### *Akkermansia* levels are distinct at different sites of the intestinal tract

Cecum samples collected at dissection day were used to determine *A. muciniphila* levels via qPCR. No age-related trends were observed, and mice fed HFD+*A. muc.* showed the highest levels (Figure 5A). Stool samples from all mice were collected monthly and during dissection. Samples from 3-, 6-, 9-m and 12-month-old mice were used to quantify *A. muciniphila* levels via qPCR. No age-related trends were observed and mice fed HFD+*A. muc.* showed the lowest levels in the stool (Figure 5B). Together, these observations suggest a site-dependent enrichment of *Akkermansia* in the intestine but failed to replicate the results from the short time pilot study (Figure 1).

**Figure 5:**
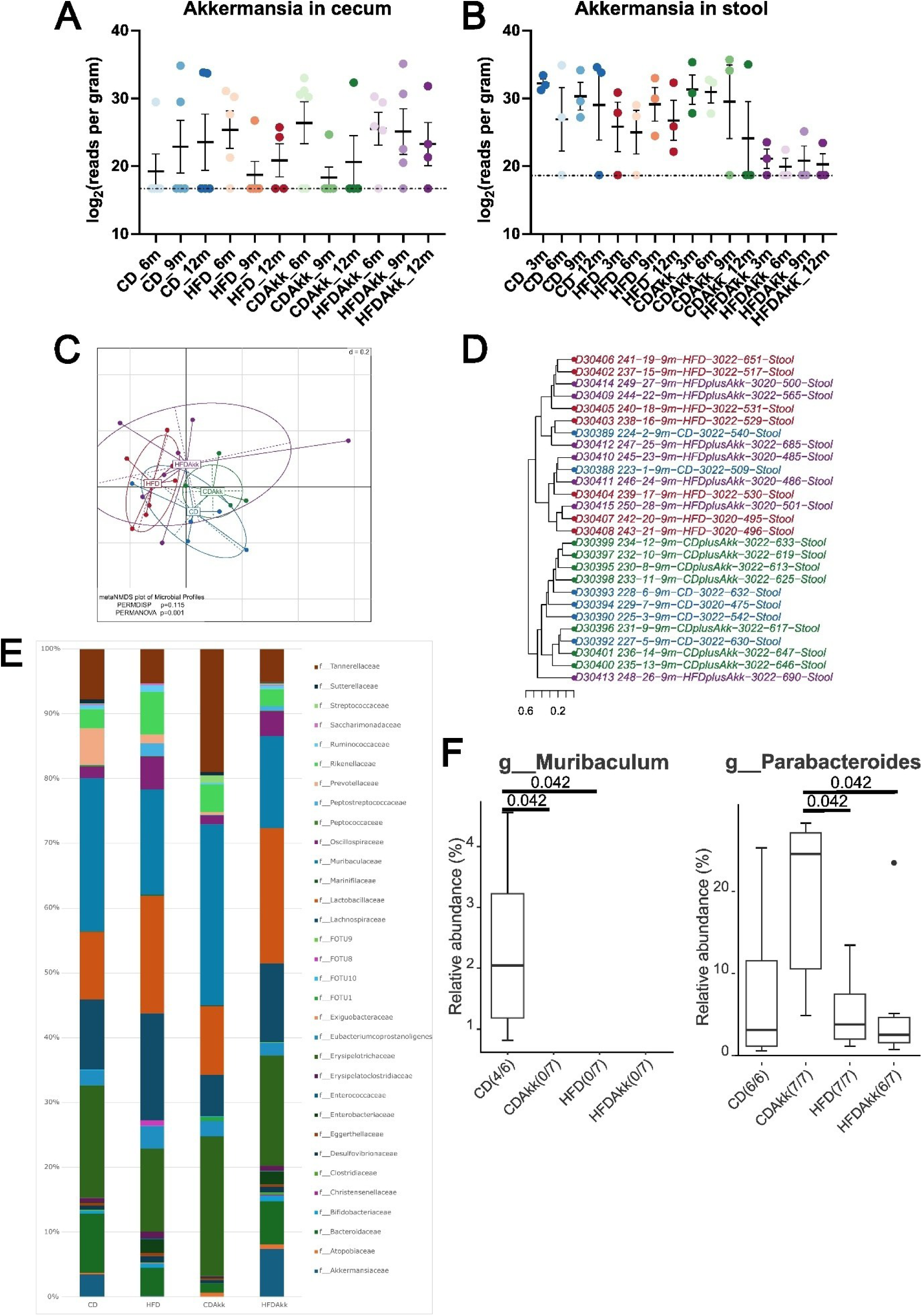
Quantification of *A. muciniphila* in cecum and stool and microbiota composition analysis reveal diet-driven differences. (A) Cecum samples were collected at dissection day and were used for estimation of *A. muciniphila* amount via qPCR. No age-related tendencies were observed. However, mice fed HFD*+A. muc.* showed the highest amount of *A. muciniphila* in the cecum content. (B) Stool samples of all mice were collected monthly. Samples of the same mice at 3-, 6-, 9- and 12-months of age were used for estimation of *A. muciniphila* amount via qPCR. No age-related tendencies were observed. However, compared to HFD-mice (p_adj_ = 0.0289) and mice fed CD+*A. muc.* (p_adj_ = 0.0014), mice fed HFD+*A. muc* showed the lowest amount of *A. muciniphila* in the stool. Results of 16S rRNA gene amplicon sequencing of stool samples from 9-month-old mice. (A-B) The dotted line indicates the limit of detection. (C-D) At Beta-Diversity, the stool microbiota significantly differed between the groups (p=0.001) with diet being the main factor clustering the samples; (E) Relative abundance of operational taxonomic units (OTUs) at family level; (F) Serial-Group-Comparisons between the cohorts showed that while g_Muribaculum (pairwise Fisher´s Exact Test) was enriched in CD-mice compared to mice fed CD+*A. muc* (p_adj_=0.0462) and HFD-mice (p_adj_=0.0462). g_Parabacteroides (pairwise Wilcoxon Rank Sum Test) was enriched in mice fed CD+*A. muc.* compared to mice fed HFD*+A. muc.* (p_adj_=0.0462).

### Composition of stool microbiota was primarily driven by diet

16S rRNA gene amplicon sequencing of stool samples from 9-month-old mice revealed significant differences in microbial composition between groups at the Beta-Diversity level, primarily influenced by diet (Figure 5C-D). The most abundant operational taxonomic units (OTUs) at family level in the stool of mice from all cohorts were *f_Muribaculaceae*, *f_Lactobacillaceae*, and *f_Erysipelotrichaceae*. Members of the *f_Akkermansiaceae* were only found in CD-fed mice and mice fed HFD*+A.muc.* (Figure 5E). Serial group comparisons indicated an enrichment of *g_Muribaculum* in CD-fed mice, and an enrichment of *g_Parabacteroides* in mice fed CD*+A.muc.* (Figure 5E). 16S rRNA gene amplicon sequencing of biopsy samples from the gastroesophageal junction (GEJ) of 9-month-old mice showed no significant differences in microbiota composition at the Beta-Diversity level between cohorts (Figure 6A-B). The most abundant OTU at family level in cardia of mice from all cohorts was *f_Lactobacillaceae* (Figure 6C). Serial group comparisons indicated reduced normalized richness in HFD-fed mice compared to CD-fed mice. Mice fed HFD*+A.muc.* showed *a* lower abundance of *g_Lactobacillus* compared to CD-fed mice (Figure 6D). Samples of the *A. muciniphila* water were collected from the drinking bottles at the preparation (D0) and at disposal (D4) day. 16S rRNA gene amplicon sequencing showed significant differences in the bacterial composition of these samples. By day 4, the abundance of *A. muciniphila* had significantly decreased in the drinking water. At the same time, the normalized bacterial richness increased, and bacteria such as *g_Pseudomonas, g_Lactococcus, g_Enterobacter* and *g_Acinetobacter* were detected in the drinking water (Figure 6E-G).

**Figure 6:**
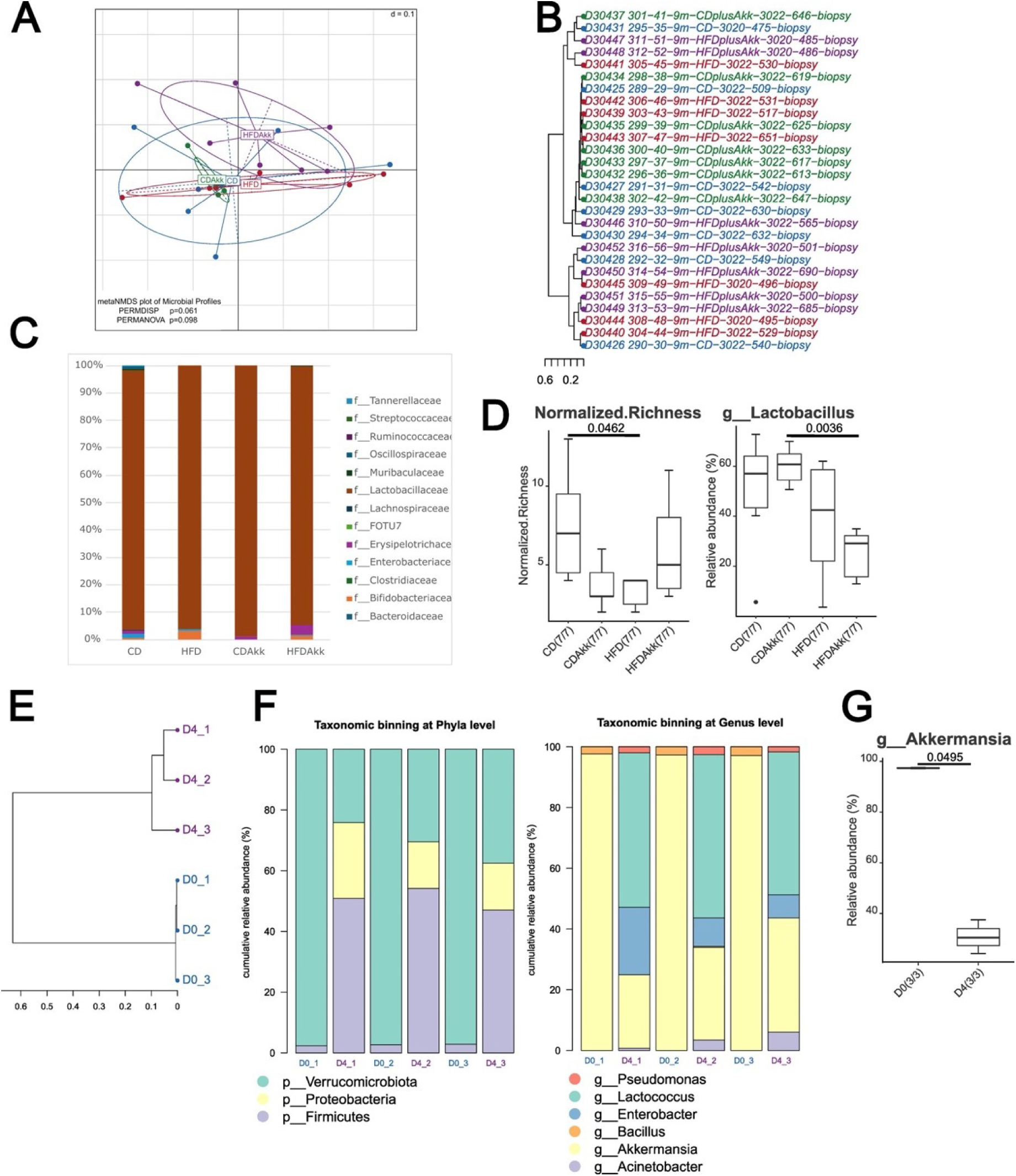
Microbiota composition at the gastroesophageal junction varies by diet, while Akkermansia stability declines over time in drinking water Results of 16S rRNA gene amplicon sequencing of biopsy-samples taken from the gastroesophageal junction (GEJ) of 9-month-old mice. (A-B) At Beta-Diversity level, the GEJ-microbiota did not differ between the cohorts; (C) Relative abundance of operational taxonomic units (OTUs) at family level; (D) Serial-Group-Comparisons between the cohorts showed a decreased Normalized Richness (pairwise Wilcoxon Rank Sum Test) in HFD-mice compared to CD-mice (p_adj_=0.0462) and a decreased abundance of g_Lactobacillus (pairwise Wilcoxon Rank Sum Test) in mice fed HFD*+A. muc.* compared to mice fed CD+*A. muc*. (p_adj_=0.0036). Results of 16S rRNA gene amplicon sequencing of *Akkermansia* water (H_2_O+*A. muc.*) the day of preparation (day 0) and at the disposal day (day 4). (E) At Beta-Diversity level, samples of *Akkermansia* water at day 0 and day 4 differed from each other; (F) Relative abundance of operational taxonomic units (OTUs) at phyla and genus level; (G) The abundance of g_*Akkermansia* (Kruskal-Wallis Rank Sum Test) decreased significantly at day 4 (p_adj_=0.0495).

## Discussion

Among the commensal bacteria of the human gut, *Akkermansia muciniphila* has attracted attention for its beneficial effects on metabolic health, mucosal barrier integrity, and anti-inflammatory activity^12–14,24–26^. In a mouse model of colorectal cancer, the administration of *A. muciniphila* significantly reduced tumor burden^21^. Similarly, in L2-IL1B mice fed a high fructose diet, we previously observed a decline in gut levels of *Akkermansia* during GEAC-carcinogenesis^23^. Given its proven safety and tolerability in humans^14^, *A. muciniphila* emerged as a compelling candidate for cancer prevention. Thus, we tested its administration in pasteurized, lyophilized form, via drinking water and evaluated its potential to prevent GEAC-development in our L2-IL1B mouse model. Contrary to our initial hypothesis that *A. muciniphila* could ameliorate disease progression, our work demonstrates that long-term administration of pasteurized *A. muciniphila* via drinking water did not prevent GEAC development in the L2-IL1B mouse model. Important limitations to this study were the experimental settings, which did not allow to stratify for diet and potentially compromised the study, microbiome composition, and housing conditions of the L2-IL1B mice.

Most studies evaluating the effects of *A. muciniphila* in murine models of cancer focus on colorectal cancer. Findings are largely inconsistent and while some reports suggest a protective effect^21,27^, others indicate that *A. muciniphila* exacerbates disease progression and increases tumor burden, although all latter studies were performed with live and not pasteurized cells^28–30^. These conflicting results also indicate that variables in experimental design, such as the mode of administration, have an impact on the disease outcomes^31^. A recent study showed that tumor development in the colon of mice colonized with human fecal microbiota is closely linked to the baseline composition of the gut microbiota of the mice rather than the disease status of the donor^32^. Importantly, evidence from human studies further supports the concept of baseline-dependent host responsiveness, as individuals with low baseline intestinal *Akkermansia* levels showed greater metabolic benefits following supplementation with pasteurized *A. muciniphila* MucT^15,16^. Together, these observations suggest that the potential of probiotics and postbiotics as a preventive or therapeutic interventions in cancer depends on host and microbial context, including the baseline composition of the microbiota, colonization efficiency, and interactions with resident microbial communities.

Macroscopic ratio, dysplasia score and mucus-production were the main parameters used to evaluate disease stage and to assess the effectiveness of the intervention. Although, we did not observe any significant overall differences, the evaluation of the two genetically identical mouse sublines (3020 and 3022) of the L2-IL1B-mouse model separately, revealed a line-specific sensitivity to dietary intervention and disease outcome. In a previous study in Munich with the subline L2-IL1B-3020, we observed an HFD-dependent acceleration of carcinogenesis. Interestingly, however, these mice did not gain weight^9^. Here, L2-IL1B-3020 mice fed a HFD, did not gain weight and exhibited a more dysplastic phenotype than L2-IL1B-3022 mice, which gained weight upon HFD and showed no phenotypic changes. Consistent with this observation of genetically identical mice having a different phenotypic outcome upon HFD, Burcelin et al. 2001^33^ also described different metabolic adaptations in genetically homogenous mice. Sublines L2-IL1B-3020 and -3022 were created from different re-derivation origins (Munich and Freiburg), and hence carry a different microbiota. Therefore, this study unintentionally included variables that were not taken into account from the beginning and which may explain the differences observed in the disease parameters.

To avoid the invasiveness of long-term administration of *A.muciniphila* via gavage, we explored its administration via drinking water. We used lyophilized, pasteurized *A.muciniphila* and to the best of our knowledge, there was no literature describing the administration of postbiotics via drinking water at the time of planning and initiation of the experiments. At a late stage of the study, we evaluated the microbial composition of the *Akkermansia* water (H_2_O+*A. muc.*) at preparation (D0) and disposal (D4) day, and found microbial changes over time, with levels of *g_Lactococcus* and *g_Enterobacter* increasing and levels of g_*Akkermansia* decreasing. The drop of *Akkermansia* in H_2_O+*A. muc.* further explains the limited biological impact of the treatment and implies that a daily replacement of H_2_O+*A. muc.* could have ensured a better outcome. A study evaluating the administration of water containing viable *L.reuteri* for four weeks, recommended a water exchange every 24-48 h^34^. Accordingly, the interval between the preparation and disposal of H_2_O+*A. muc.* of four days, and the overall supplementation with *Akkermansia* via the drinking water might have been too long. In rats, the long-term use of a non-food grade, experimental, multispecies probiotic mixture has been found to increase systemic inflammation. This suggests that probiotics intended for human use should be carefully evaluated for potential adverse effects associated with long-term administration^35^. Although microbes and microbe-derived molecules are getting more attention in the anti-tumor therapy, the mechanisms underlying their tumor-suppressive activity remain poorly understood. In addition to intrinsic factors of microbes and microbe-derived molecules, such as stability throughout the gastrointestinal tract^36^, dosage, route of administration, treatment duration, and potential interactions with drugs have to be thoroughly evaluated before probiotics can be implemented in clinical oncology^37^.

In summary, we demonstrate that the oral administration of pasteurized, lyophilized bacteria via drinking water is a feasible and less invasive alternative to traditional gavage, provided the water is replaced daily. Our work showed that the supplementation with pasteurized *A. muciniphila* under the given experimental conditions does not alter GEAC progression in L2-IL1B mice. Moreover, this work emphasizes the importance of accounting for environmental variables when testing for preventive and therapeutic approaches in a preclinical and also very likely clinical setting. GEAC carcinogenesis is strongly associated with dietary habits and obesity. Previous studies have shown that diet significantly influences the composition and activity of the gut microbiota, thereby affecting epithelial homeostasis^9,23,38^. This work further supports the concept of incorporating dietary interventions into cancer prevention strategies. Specifically, reducing the intake of saturated fats and refined sugars while increasing the intake of fiber-rich foods that support the growth and metabolism of multiple microbes. Thus, rather than relying on the supplementation of a (single) bacterial species, dietary approaches that promote the growth and persistence of beneficial microbial communities offer a more effective preventive strategy.

## Materials and Methods

### Mouse husbandry and ethical approval

Wildtype (WT) C57BL6 mice, as well as the 3020 and 3022 lines of the L2-IL1B mouse strain, were maintained as in-house colonies at the Center for Experimental Models and Transgenic Services (CEMT) at the University Hospital Freiburg. The animal experimental work was approved by the Regional Council of Baden-Württemberg under the animal experimental permits X-22/07D and G-22/121. All animal experiments were performed in accordance with the guidelines and regulations set out in the German Animal Welfare Act (Tierschutzgesetz). The mice were kept under specific-pathogen-free (SPF) conditions in the CEMT animal facility in Freiburg. Mice were housed in groups of up to five animals in individually ventilated cages and were maintained in 12-hour day-to-night cycles.

### Preliminary experiment to test the administration of *A. muciniphila* via drinking water

The traditional method of administering drugs or bacterial solutions to rodents orally is called oral gavage. This method is invasive and causes a lot of stress to the animals. Given the large number of mice (around 156), the planned long-term supplementation of *A. muciniphila,* and the complications associated with gavaging, we decided to test this alternative method of administration via drinking water in 8-week-old wildtype (WT) C57BL6 mice (n=8, 4 females and 4 males). Lyophilized pasteurized *Akkermansia muciniphila* Muc^T^ (ATCC BAA-835) was commercially produced as described previously and provided as powder containing 380 B cells, determined as Total Fluorescent Units (TFU), per gram^39^. This product meets the standards for administration to humans and is therefore approved by the European Food Safety Authority (EFSA, https://www.efsa.europa.eu/en/efsajournal/pub/6780). The concentration (10^9^ cells/mL) of the bacteria solution was defined based on values of the literature that varied between 10^6^ and 10^10^ cells/mL^13,40,41^. The bacteria solution was prepared in sterile conditions by adding the bacterial powder to the drinking water provided by the animal facility. The bacteria solution was administered for five weeks and was prepared every 4 days. Drinking bottles containing the bacteria solution were shaken every 2 days to avoid sedimentation of the powder. The daily intake of drinking water containing pasteurized *A. muciniphila* (H_2_O+*A.muc.*) was estimated by weighting the bottles the day the bacteria solution was prepared and the day the bottles were exchanged. The weight difference of the bottles was divided by the number of days between H_2_O+*A. muc.*-preparation and bottle exchange. Stool samples were taken every 3-4 days. For stool sampling, every mouse was separately placed in plastic cup for a short time (maximally 10 minutes). The fresh stool samples directly collected from the cup, were snap-frozen in liquid nitrogen and stored at -80°C until processing for detection of *A. muciniphila* via qPCR

### Calculation for bacterial solution

The concentration of pasteurized *A. muciniphila* in the bacteria solution (10^9^ cells/mL) was defined based on the literature^13,40,41^. The amount of powder needed for preparing 150 mL of bacteria solution was calculated following the calculation below:

**Equation 1**: General equation for calculating the amount of *A. muciniphila* powder needed for treatment

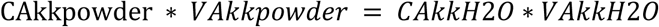

The following equation resulted considering that V_Akkpowder_ [g] was unknown and C_Akkpowder_=3.8*10^11^ cells/g; C_AkkH2O_=10^9^ cells/mL and V_AkkH2O_=150 mL (content drinking bottle). To simplify the calculation, it was assumed that 1 mL=1 g

**Equation 2**: Calculation of *A. muciniphila* powder needed for treatment

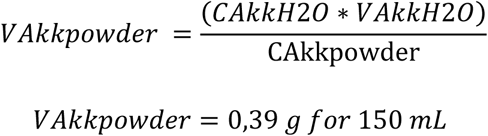

### Dietary Treatment

To facilitate the collection of mice needed for this study (around 156), mice from two different mouse lines (3020 and 3022) with exact the same genetic background were considered. Mice were initially fed a standard chow diet and water *ad libitum* until the start of the dietary treatment. At 8-10 weeks of age, mice were randomly assigned to one of the experimental diets (**Fehler! Verweisquelle konnte nicht gefunden werden.**): control diet (CD, Ssniff, S5745-E702) or high fat diet (HFD, Ssniff, S5745-E712).

**Table 1:** Composition of the Experimental Diets.

| **Diet Purchased at Ssniff** | **Control Diet<br>S5745-E702** | **High Fat Diet<br>S5745-E712** |
|---|---|---|
| Crude Nutrients (%) |  |  |
| Protein | 21.1 | 21.1. |
| Fat | 5.1 | 25.1 |
| Fiber | 5.0 | 5.0 |
| Ash | 5.4 | 5.4 |
| Starch | 45.9 | 26.7 |
| Sugar | 6.1 | 6.1 |
| Additives [/kg] |  |  |
| Vitamin A | 18 000 IE/IU | 18 000 IE/IU |
| Vitamin D<sub>3</sub> | 1 800 IE/IU | 1 800 IE/IU |
| Vitamin E | 180 mg | 180 mg |
| Vitamin C | 36 mg | 36 mg |
| Copper | 14 mg | 14 mg |

Mice randomly selected for the *A. muciniphila* treatment additionally received drinking water supplemented with pasteurized *A. muciniphila* from the 4^th^ month of age until dissection date (Figure 1). Food consumption was assessed in 4-month-old mice by weekly recording the weight of the food in selected cages over a period of four weeks. Drinking behaviour was assessed in 5-month-old mice by daily recording the weight of the drinking bottles in the same selected cages over a period of four days. Both dietary behaviours were evaluated on the same mice at the same time of the day (between 12:00 and 14:30). The body weight of the mice was assessed weekly from the fourth month of age until date of dissection.

### Tissue Preparation for Phenotype Evaluation

Mice were euthanized by an isoflurane (30372.00.00, Piramal) overdose with subsequent cervical dislocation at approximately 6, 9 and 12 months of age. Body weight was registered. Upon dissection, the weight of liver and spleen were registered, a piece of each organ was collected and snap-frozen. The esophagus, stomach, small intestine, cecum and colon were also removed and washed with DPBS.

The stomach was opened along the long curvature using scissors, food residuals were collected and stomach was cleaned in DPBS. Then, the esophagus was opened from distal to proximal site. Stomach and esophagus were spread on a piece of absorbent paper. Pictures were taken with the Zeiss Stemi 508 stereomicroscope (Zeiss) for macroscopic evaluation. Content of cecum and colon were collected and snap frozen in liquid nitrogen. A piece of cardia was collected in 300 µl RNAprotect Tissue Reagent (76104, Qiagen). The collected samples were then transferred to -80 °C for long-term storage. Additionally, two pieces of the tail were collected and frozen at -20 °C until genotyping.

The remaining organs (esophagus and stomach, liver and spleen) were placed in histology cassettes and immersed together with the intestines in 4 % Paraformaldehyde (PFA) for 24-72 h. After fixation in 4 % PFA, organs were washed in distilled water and transferred to 70 % EtOH. Then, intestines were opened longitudinally with scissors, rolled as swiss rolls (from proximal to distal site) with a toothpick and then also placed in histology cassettes. Organs were kept in 70 % EtOH for max. 10 days until overnight dehydration in increasing concentrations of EtOH and xylene in the tissue processing unit (Leica TP1020). The day after, tissues were embedded in paraffin, cooled, and stored at room temperature. When needed, the Formalin-Fixed Paraffin-Embedded (FFPE) tissue blocks were precooled at approx. -15°C on a cooling plate, cut into 2.5 µm sections with a microtome, transferred to a 45 °C warm water bath to straighten until mounting on microscope slides. Sections were air dried overnight at room temperature and stored in light protecting boxes for downstream processing. To increase tissue attachment of the sections to the glass, slides were heated at 60 °C for 60 min previous to staining procedures. Slides were scanned and evaluated in the free available software QuPath (Version 0.2.3.). For an automated PAS and AB evaluation of the previously defined BE-region, a slide-dependent intensity threshold of the staining was determined using Gaussian prefilter. For the Ki67 evaluation, the positive cell detection option was used with a manually adjusted, slide-dependent threshold. Positive and total cell nuclei were automatically detected in the previously defined BE areas of the slide. For the CD44 evaluation, a slide-dependent threshold was created. Using the pixel classifier, CD44-positive objects in the previously defined BE areas were created.

### Macroscopic scoring

Pictures taken from stomach and esophagus during dissection were evaluated by calculating the area of the cardia by the diameter of the stomach using the freely available software ImageJ.

### Hematoxylin and Eosin (H&E) Staining

FFPE-sections were first baked at 60 °C for 1 h, deparaffinized in Roti-Histol (2x 10 min, 6640.1, Roth), dehydrated with graded alcohol (2x 100 % for 5 min, 2x 96 % for 2 min, 2x 70 % for 2 min), rinsed with running dH2O (3-5 min) and stained for basophilic-structures with undiluted Mayer haemalaun (10 min, 25099, Waldeck). After rinsing with running Tap water for 10 min, sections were stained for acidophilic structures with 0.33 % Eosin (1.7 % stock solution diluted with 96 % EtOH, 1:5, 3801601E, Surgipath, Leica), rehydrated with 96 % EtOH and Isopropanol (25 sec each), and immersed in Roti-Histol (2x 1.5 min). After completion, stained slides were mounted in Pertex embedding medium (00811-EX, HistoLab) and covered with a coverslip.

**Table 2:** Specifications of primary antibodies for Immunohistochemistry.

| Target Antigen | Purpose | Manufacturer | Article Nr. | 1<sup>st</sup> Ab: concentration and incubation | 2<sup>nd</sup> Ab and Blocking Serum |
|---|---|---|---|---|---|
| Ki67 | marker for Proliferation | Abcam | AB15580 | 1:1000<br>1-2 h at RT | Goat-anti-rabbit 1:1000 |
| CD44 | Cancer-associated marker | Proteintech | 16884944 | 1:1750<br>1-2 h at RT | Goat-anti-rabbit 1:1000 |

H&E-stained sections were scored for dysplasia by an experienced gastroenterologist who was blinded to the identity of the specimens. Dysplasia was evaluated by the amount of cellular atypia and presence of low-or high-grade dysplasia in single or multiple glands. A score of 0 was given if no dysplasia was observed; a score of 1 if superficial epithelial atypia was observed; a score of 2 if atypia of glandular complexity was observed; a score of 3 if low-grade dysplasia was observed; and a score of 4 if high-grade dysplasia was observed.

### Periodic-Acid-Schiff (PAS) reaction with Alcian Blue (AB) Staining

FFPE-sections were first baked at 60 °C for 1 h, deparaffinized in Roti-Histol (2x 10 min), dehydrated with graded alcohol (2x 100 % for 5 min, 2x 96 % for 2 min, 2x 70 % for 2 min), rinsed with running dH2O (3-5 min), immersed in Alcian Blue (1431.2, Roth) for 15-20 sec, washed in running tap water for 2-3 min and rinsed in dH2O for 15 sec. Subsequently, sections were immersed in Periodic Acid for oxidation (5-10 min, A6084-10, Morphisto), washed, rinsed, immersed in Schiff’s Reagent (15 min, X900.2, Roth), washed and rinsed again. After counterstaining the sections with Hematoxylin (Gil III, 25099, Waldeck) for 30-60 sec and washing, sections were rehydrated with graded alcohol (2x 70 % for 2 min, 2x 96 % for 2 min, 2x 100 % for 5 min) and immersed Roti-Histol (2x 1.5 min). After completion, stained slides were mounted in Pertex embedding medium (00811-EX, HistoLab) and covered with a coverslip.

### Immunohistochemistry (IHC)

IHC was performed in glass containers and in a moist, light protected chamber. For incubation steps, tissue on the slides was overlaid completely with 200 µl of the respective solutions. Washing buffer TBST (TBS with 0.05 % TWEEN-20), 3 % H_2_O_2_ in DPBS and 3 % BSA in TBST were prepared in advance.

FFPE-sections were first baked at 60 °C for 1 h, deparaffinized in Roti-Histol (2x 10 min) and dehydrated with graded alcohol (2x 100 % for 5 min, 2x 96 % for 2 min, 2x 70 % for 2 min). After antigen retrieval with citrate buffer (pH=6, 10x, C9999, Sigma-Aldrich) in a pressure cooker (2100-Retriever, aptum), a hydrophobic barrier was drawn around the tissue with a PAP-pen (VEC-H-4000, Vector Laboratories). Sections were then washed with TBST (3x 5 min) and the endogenous peroxidase activity was quenched using 3 % H_2_O_2_ /PBS (10 min at RT). After another washing step (3x 5 min with TBST), the sections were blocked with 3 % BSA/TBST + 5 % Goat Serum (S-1000-20, Vector Laboratories) + Streptavidin (1 h at RT; SP-2002, Vector Laboratories). Following incubation with the 1^st^ Antibody (**Fehler! Verweisquelle konnte nicht gefunden werden.**) in 3 % BSA/TBST + Biotin (1-2 h at RT; SP-2002, Vector Laboratories), and subsequent washing, the sections were incubated with the 2^nd^ Antibody (Goat Anti-Rabbit IgG Antibody (H+L), Biotinylated, BA-1000-1.5, Vector Laboratories) in 3 % BSA/TBST for 30 min at RT, and were washed again. For increasing the signal intensity, sections were incubated with the Avidin-Biotin-Complex (VECTASTAIN® Elite® ABC-HRP Kit, PK-6100, Vector Laboratories) for 30 min at RT and were subsequently washed. For signal detection, the sections were incubated with 3,3’-diaminobenzidine (DAB Substrate Kit, SK-4100) for 2.5 min and washed shortly with distilled water. Cell nuclei were labeled with haematoxylin (Gil III, 25099, Waldeck) for 20-40 s. Sections were the rehydrated with graded alcohol (2x 70 % for 2 min, 2x 96 % for 2 min and 2x 100 % for 5 min) and immersed Roti-Histol (2x 10 min). After completion, stained slides were mounted in Pertex embedding medium (00811-EX, HistoLab) and covered with a coverslip.

### Flow-Cytometry for Analysis of Immune Cell Levels

#### Cell Isolation

Predigestion buffer (LPDK) and buffer for fluorescence activated cell sorting (FACS) were prepared in advance with reagents mainly purchased from Thermo Fisher Scientific. LPDK buffer consisted of 1x HBSS (14175-095) + 1 % P/S (15140122), 5 mM EDTA (1013545423) and 5 % FBS (A56707-01). FACS buffer consisted of DPBS, 2 mM EDTA and 2 % BSA.

Freshly isolated cardia, cecum and distal colon were transferred into individual 50 mL collection tubes containing 0.5 mL LPDK (prewarmed at RT) and subsequently chopped into small pieces. After adding 4.5-9.5 mL LPDK into each collection tube, tissue was incubated under continuous rotation at 37°C for 20 min. Tissue was then mechanically disrupted by pipetting up and down the content of the collection tubes with a 10-25 mL pipette. Collection tubes were left on ice for 10 min to allow sedimentation of the tissue. Cell suspensions were passed through a 40 µm cell strainer and subsequently centrifuged at 4 °C and 400 g for 5 min. After discarding the supernatant, cell pellets were resuspended in 0.5 mL HBSS + 1% P/S and stored on ice until further use. Tissue that remained in the collection tubes after straining the cell suspension, was enzymatically digested in Dissociation C tubes (130-093-237, Miltenyi Biotech) containing 2.35 mL RMPI + 1% P/S and the enzymes (100 µL enzyme D, 50 µL enzyme R, 12.5 µL enzyme A) of the Lamina-Propria Dissociation kit (130-097-410, Miltenyi Biotech). Digestion was induced by incubating the tissue in the “gentleMACS™ Octo Dissociator” (Miltenyi Biotec, program “37C_m_LPDK_1 [∼25 min]). Content of the Dissociation C tubes was then passed through a 40 µm cell strainer and subsequently centrifuged at 4 °C and 400 g for 5 min. After discarding the supernatant, cell pellets were resuspended in 0.5 mL HBSS + 1% P/S. The isolated cells from the cell suspension and the tissue were then pooled together and stored on ice until staining with antibodies.

Once removed, spleen was stored in DPBS on ice until further processing during the incubation of the epithelial tissue at 37 °C. For the isolation of the spleenocytes, ⅔ of the spleen were pressed through a 40 µm cell strainer placed on a 50 mL collection tube containing 1 mL DPBS. 4-9 mL DPBS were added and cell suspension was centrifuged at 4°C and 400 g for 5 min. After carefully discarding the supernatant, resulting pellet was resuspended in 1 mL HBSS + 1% P/S and stored on ice until staining with antibodies.

#### Cell staining with antibodies

Collection tubes containing the cell suspensions were centrifuged at 4 °C and 400 g for 5 min. Each pellet of epithelial cells was resuspended in 200 µL DPBS and each pellet of spleenocytes was resuspended in 1000-2000 µL. Cells suspensions were distributed in a 96 well plate with V-bottom for staining with antibodies.

For the negative control, 20-30 µL of every cell suspension were collected in an additional well. For the single stainings, the spleenocyte solution was distributed in eight wells corresponding to the eight different antibodies used in this panel (**Fehler! Verweisquelle konnte nicht gefunden werden.**). For the single stain of the viability maker Zombie NIR, a 1:1 life to dead cell ratio was required. Dead cells were prepared by heating half of the cells at 65°C for 5 min. Single stainings and master mix (MM) were prepared in dark 1.5 mL tubes according to the dilutions of **Fehler! Verweisquelle konnte nicht gefunden werden.**. Single stainings were DPBS-based, and MM contained antibodies diluted in 1:1 DPBS and Brilliant Violett Stain buffer (BSV; 563794, BD Horizon). Prior to use, antibodies were vortexed and centrifuged at max. speed for 3 min. For the Fc Block solution, anti-CD16/CD32 (3101344, BD Biosciences) was added into FACS buffer in a 1:100 ratio.

**Table 3:** Antibodies used for the immune phenotyping of the tissue via Flow Cytometry.

| Laser | Filter | Fluorochromes | Antibody | Dilution | Reference |
|---|---|---|---|---|---|
| 488 nm (Blue) | 530/30 | FITC/AF488/ZombieGreen | CD3-FITC | 50 | 108431, eBioscience |
| 640 nm (Red) | 660/20 | APC/AF647 | F4/80-APC | 200 | 17-4801-82, Invitrogen |
|  | 730/40 | A700 | CD45-AF700 | 100 | 103128, BioLegend |
|  | 780/60 | APC-Cy7/e780 | Zombie_NIR-APC-Cy7 | 800 | 423105, BioLegend |
| 405 nm (Violet) | 450/40 | PacBlue/BV421/e450 | Cd11b-e450 | 200 | 2628916, Invitrogen |
|  | 525/50 | BV510 | CD4-BV510 | 200 | 100449, BioLegend |
|  | 585/15 | BV570 | GR-1-BV570 | 200 | 108431, BioLegend |
| 355 nm (UV) | 515/30 | BUV496 | CD8-BUV496 | 200 | 364-0081-82, Invitrogen |

After preparing the single stains, the MM and the Fc Block solution, the 96 well plate with V-bottom containing the cells was centrifuged at 4 °C and 400 g for 5 min. Supernatant was carefully discarded, pellets in the sample wells and single stain wells were resuspended in 20 µL Fc Block solution. Pellet in the unstained well was resuspended in 50 µL DPBS. Plate was left at RT for a 10 min incubation. Cells were stained by adding either 30 µL single stain or 30 µL MM to each well. After incubation for 20 min at RT, cells were washed twice by centrifuging the plate at 4 °C and 400 g for 5 min, discarding the supernatant and resuspending the pellets in 180 µL FACS buffer. After the second washing step, pellets were resuspended in 150 µL Fix & Store buffer (1:1 PFA:DPBS). Plate was kept at 4 °C in the dark overnight until flow cytometry analysis the day after using the BD LSRFortessa^TM^.

To avoid clogging the pipe system of the Fortessa, the content of every well was passed through a 40 µm filter, which was subsequently rinsed with additional 150 µL Fix & Store buffer. The flow cytometry analysis was performed by duplicating the experiment done for panel establishment without data in the BD FACSDiva^TM^ Software. The spectral overlap of the single stain mix was adjusted and transferred into the samples. The resulting data were exported as FCS files and analyzed in FlowJo (Version v10.10, BD Life Sciences) using a template created during panel establishment.

### Quantification of *A. muciniphila* in stool and cecum content via quantitative PCR

*Akkermansia muciniphila* was quantified by quantitative PCR. Protocol of gDNA extraction from cecal and fecal samples for subsequent qualitative PCR amplification and detection of *A. muciniphila* was based on the method of Turnbaugh et al., 2009^42^ and Ubeda et at., 2012^43^. 5M NaCl- and 3M Sodium Acetate (pH 5.2)-solutions were prepared with Ampuwa® water and autoclaved before use. Extraction buffer was also previously prepared and consisted of 200 mM Tris (pH 8; 10259194, Invitrogen^TM^), 200 mM NaCl and 20 mM EDTA (1013545423, Thermo Fisher Scientific). Samples stored in 2 mL tubes were taken from the - 80 °C. 3 small spatula spoons of 0.1 mm dimeter zirconia/glass beads (N033.1, Roth), 500 µL extraction buffer, 210 µL 20 % SDS (1057.1, Roth) and 500 µL ROTI® phenol:chloroform:isoamylalcohol (A156.1, Roth) were added to each sample. Bacteria cells were lysed with the TissueLyser LT (85600, Qiagen) on max speed (50 s^-1^) at RT for 4 min. Samples were then centrifuged at RT and 14 000 g for 5 min. The resulting supernatant of every sample was transferred to a 1.5 mL tube containing 500 µL phenol:chloroform:isoamylalcohol. Samples were shortly mixed by inversion (2-3x) and centrifuged again at RT and 14 000 g for 5 min. The resulting supernatant of every sample was transferred to a 2 mL tube containing 1 mL 96 % EtOH and 50 µL 3M Sodium Acetate (567422, Merck). Samples were shortly mixed by inversion (2-3x) and centrifuged at 4 °C and 14 000 g for 30-60 min. Supernatants were discarded and the pellets were resuspended in 500 µL ice-cold 70 % EtOH. Samples were then centrifuged again at 4°C and 14 000 g for 15 min. Supernatants were discarded and the pellets were left to dry for 5 min. Pellets were resuspended in 150 µL TE buffer (pH 8; AM9849, Thermo Fisher Scientific) and stored at 4°C overnight. The day after, extracted gDNA was purified using the NucleoSpin gDNA clean-up kit (12783391, Macherey-Nagel) following manufacturer’s instructions. gDNA concentration [ng/µL] was measured with the Nanodrop® Spectrophotometer ND-1000 (Peqlab). The amplification and detection of *A. muciniphila* via quantitative PCR was performed following the method described by Brugiroux, Beutler^44^ using the primers: YL44_Exonucl._fwd (CGGGATAGCCCTGGGAAA) and YL_44_Exonucl._rev (GCGCATTGCTGCTTTAATCTTT) and the probe (HEXTGGGATTAATACCGCATAGTA-BHQ1)

The amount of *A. muciniphila* [reads/g] was calculated considering the weight of the sample [g], the concentration of gDNA in the sample [ng/µL], the mean concentration in the qPCR wells (duplicates) per sample [reads/ 5ng DNA] and the 50 µL of buffer required to elute the DNA after the extraction.

**Equation 3**: Calculation for assessing the content of *A. muciniphila* via quantitative PCR

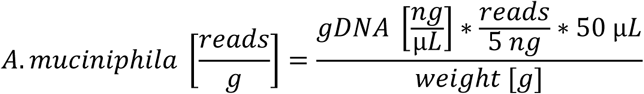

### 16S rRNA gene amplicon sequencing

16S rRNA gene amplicon sequencing was performed to study changes occurring at the local level in the microbiota at the gastroesophageal junction, as well as at the distal level in the gut. We were also interested in assessing the bacterial composition of the drinking water containing pasteurized *A. muciniphila* (H_2_O+*A. muc.*). Fecal (snap-frozen)- and cardia (in RNAlater-stored)- samples of 9-month-old mice (6-7x) from each dietary intervention (CD, HFD, CD+Akk, HFD+Akk), as well as H_2_O+*A. muc.*-samples, were sent to the Core Facility Microbiome of the Technical University of Munich (TUM) for processing and 16S rRNA amplicon (V3-V4) sequencing. Sample processing followed the protocol described by Reitmeier et al., 2020^45^ and consisted of DNA isolation, library construction by PCR, library cleaning and sample preparation. For 16S rRNA Gene Sequencing, the Illumina MiSeq (Illumina, San Diego, USA) was used. The resulting demultiplexed FASTQ files (forward and reverse file for each sample) were transformed into Operational Taxonomic Unit (OTU) tables using IMNGS2 (https://www.imngs2.org)^46^, a web-based platform for processing 16S rRNA amplicon datasets. Downstream analysis of the OTU table was performed using Rhea^47^, a R-based pipeline for data analysis and visualization.

### Statistics

Unless stated otherwise, the statistical analysis was performed using GraphPad Prism 10.2.2. for Windows. Comparison of more than two groups per data set was performed first by testing each data set for normality using the Shapiro-Wilk method and assessing the difference between the variance (SD) of the groups using the Brown-Forsythe test. If data passed the normality test and the SDs were assumed to be equal, an Ordinary one-way ANOVA with Tukey´s multiple comparisons test was performed. If the data passed the normality test and the SDs were significantly different, a Brown-Forsythe and Welch ANOVA with Dunnett’s T3 multiple comparisons test was performed. If the data did not pass the normality test, a Kruskal-Wallis with Dunn´s multiple comparisons test was performed. Dot plots are depicted as Mean with SEM.

## Authors contributions

**Study, concept and design:** Andrea Proaño-Vasco, Michael Quante,

**Acquisition of data:** Andrea Proaño-Vasco, Ida Marlen Sieroslawski

**Analysis and interpretation of data:** Andrea Proaño-Vasco, Ida Marlen Sieroslawski, Martin Borgmann

**Drafting the manuscript:** Andrea Proaño-Vasco, Ida Marlen Sieroslawski, Michael Quante

**Critical revision of the manuscript for important intellectual content and funding acquisition:** Andrea Proaño-Vasco, Ida Marlen Sieroslawski, Michael Quante, Anneleen Segers, Bärbel Stecher, Willem M. de Vos, Robert Thimme, Timothy C. Wang

**Statistical analysis:** Andrea Proaño-Vasco, Ida Marlen Sieroslawski

**Obtained funding:** Michael Quante

**Technical or material support:** Anneleen Segers, Willem M. de Vos, Bärbel Stecher, Céline Ritzkowski, Sophia Eichner, Martin Borgmann, Alexander Kuznetsov, Elisabeth Niedermeier, Matthias Reinscheid, Julia Strangmann

**Study supervision:** Michael Quante

## Data availability

The 16S rRNA-seq data generated in this study have been deposited in the Sequence Read Archive (SRA) under BioProject accession number: PRJNA1533883

## Abbreviations

A.muc.: Akkermansia muciniphila
BE: Barrett’s Esophagus
CD: Control Diet
GEAC: Gastroesophageal Adenocarcinoma
GEJ: Gastroesophageal Junction
HFD: High Fat Diet
HFrD: High Fructose Diet
HGD: High grade dysplasia
LGD: Low grade dysplasia

---

**Supplementary Figure 1:**
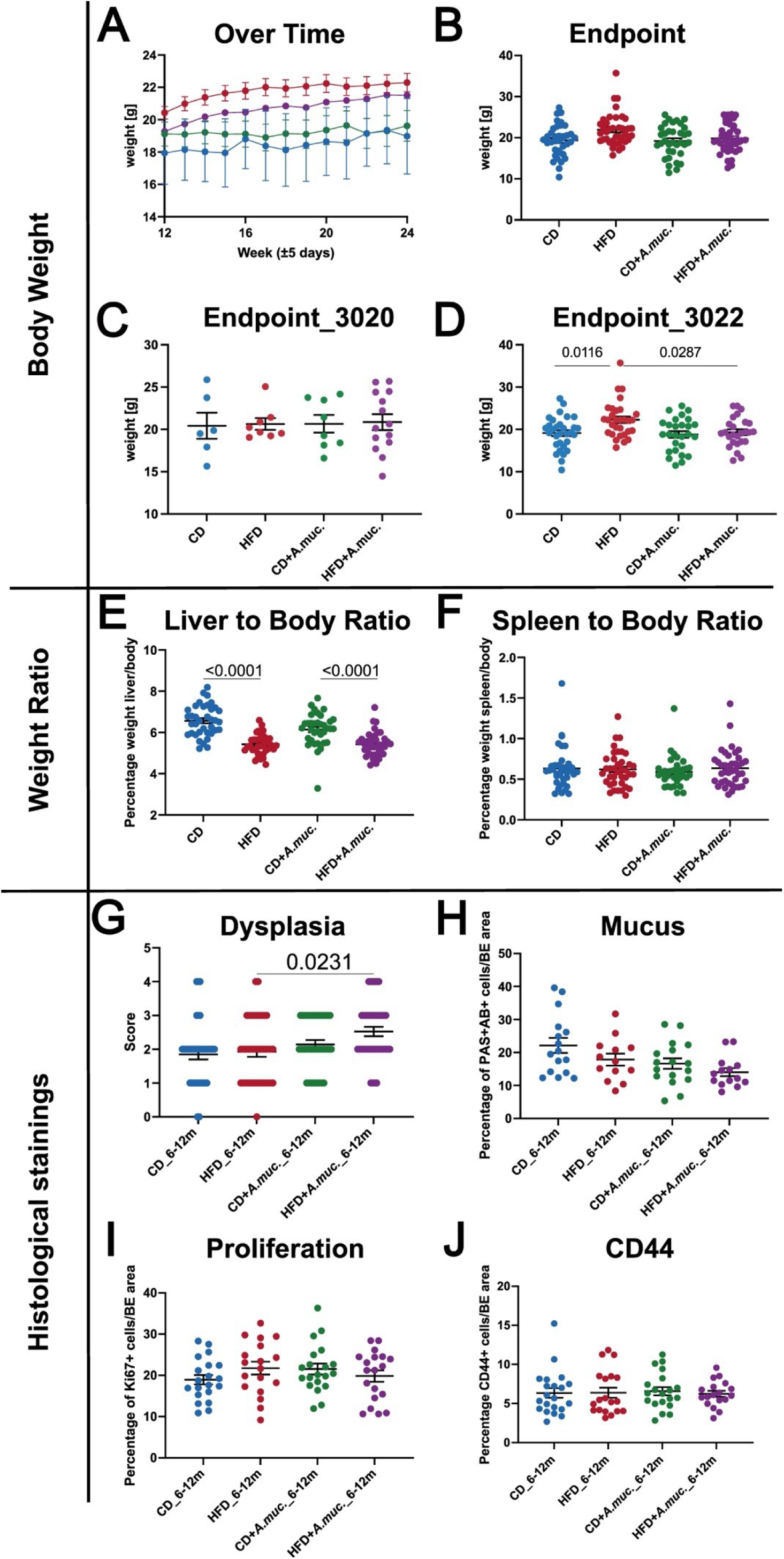
Age independent phenotypic effects of body weight, organ weights of liver and spleen, macroscopic tumor scores and histological stainings show no significance of diet or *A. muciniphila* supplementation. (A) Body weight over time was assessed weekly and showed a similar tendency in mice from all the cohorts (n_CD_ = 4, n_HFD_ = 50, n_CD*+A. muc.*_ = 17, n_HFD*+A. muc.*_ = 46); (B-D) At dissection date, body-, liver- and spleen-weight were registered. (B) There was no difference in body weight between treatment groups; (C) Liver to Body ratio was decreased in HFD-mice and mice fed HFD+*A. muc.* compared to CD-mice and mice fed CD*+A. muc.*, respectively: CD vs. HFD, p_adj_ <0.0001; CD+*A. muc.* vs. HFD+*A. muc.*, p_adj_ <0.0001; (D) There was no difference in Spleen to Body ratio between treatment groups. (F) At dissection, the stomach was opened and placed on absorbent paper. Images were captured for macroscopic evaluation; There was no difference in the Macroscopic Ratio between the different cohorts; (F-I) FFPE-sections of the Gastroesophageal Junction were stained for H&E, PAS and AB, as well as for Ki67 and CD44 via IHC; (F) Increased dysplasia score in mice fed HFD+*A. muc*. compared to HFD-mice (p_adj_ = 0.0231); (G) Decreased mucus production in mice treated with *A. muciniphila*; (H-I) No difference in proliferation rate and CD44 expression between treatment groups. (B-I) Graphs are depicted as Mean ± SEM.

**Supplementary Figure 2:**
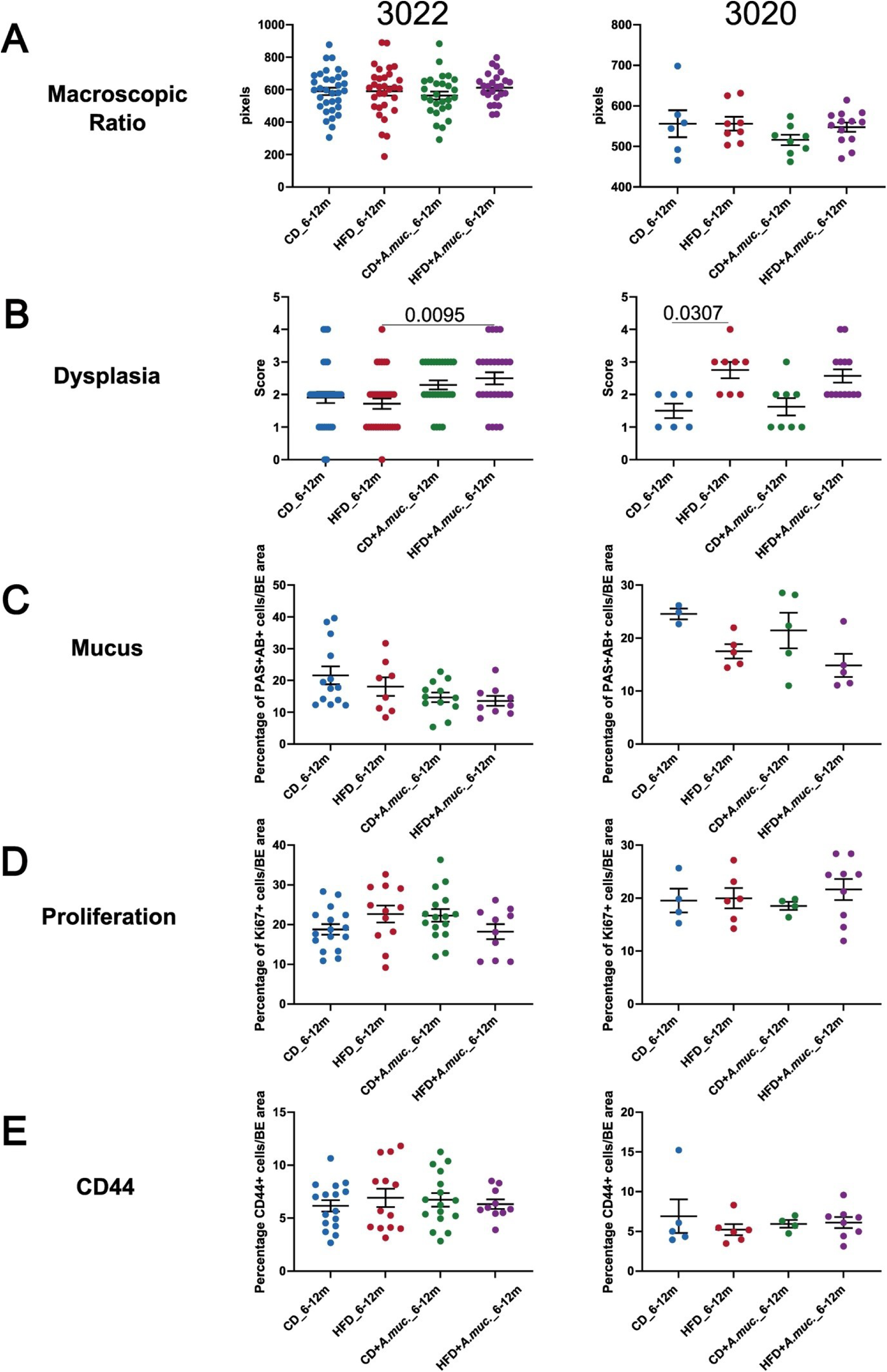
Tendencies in dysplasia score and mucus ratio are linked to the mouse line (A) While in L2-IL1B-3022 mice there was barely a difference in the macroscopic ratio at the gastroesophageal junction, L2-IL1B-3020 mice fed HFD+*A. muc.* had a slightly increased macroscopic ratio than L2-IL1B-3020 mice fed CD+*A. muc.*; (B) L2-IL1B-3022 mice fed HFD+*A. muc.* showed an increased dysplasia compared to L2-IL1B-3022 mice fed HFD (p_adj_ = 0.0095). L2-IL1B-3020 mice fed HFD showed an increased dysplasia compared to L2-IL1B-3020 mice fed CD (p_adj_ = 0.0307); (C) Despite not being significant, in the line L2-IL1B-3020, HFD-mice and mice fed HFD+*A. muc.* showed lower levels of mucus compared to mice fed CD+*A. muc*. and CD-mice. This tendency was not observed in line L2-IL1B-3022. (D-E). Proliferation rate and expression of CD44 was similar among the cohorts of both L2-IL1B-3020 and -3022. Graphs are depicted as Mean ± SEM.

**Supplementary Figure 3:**
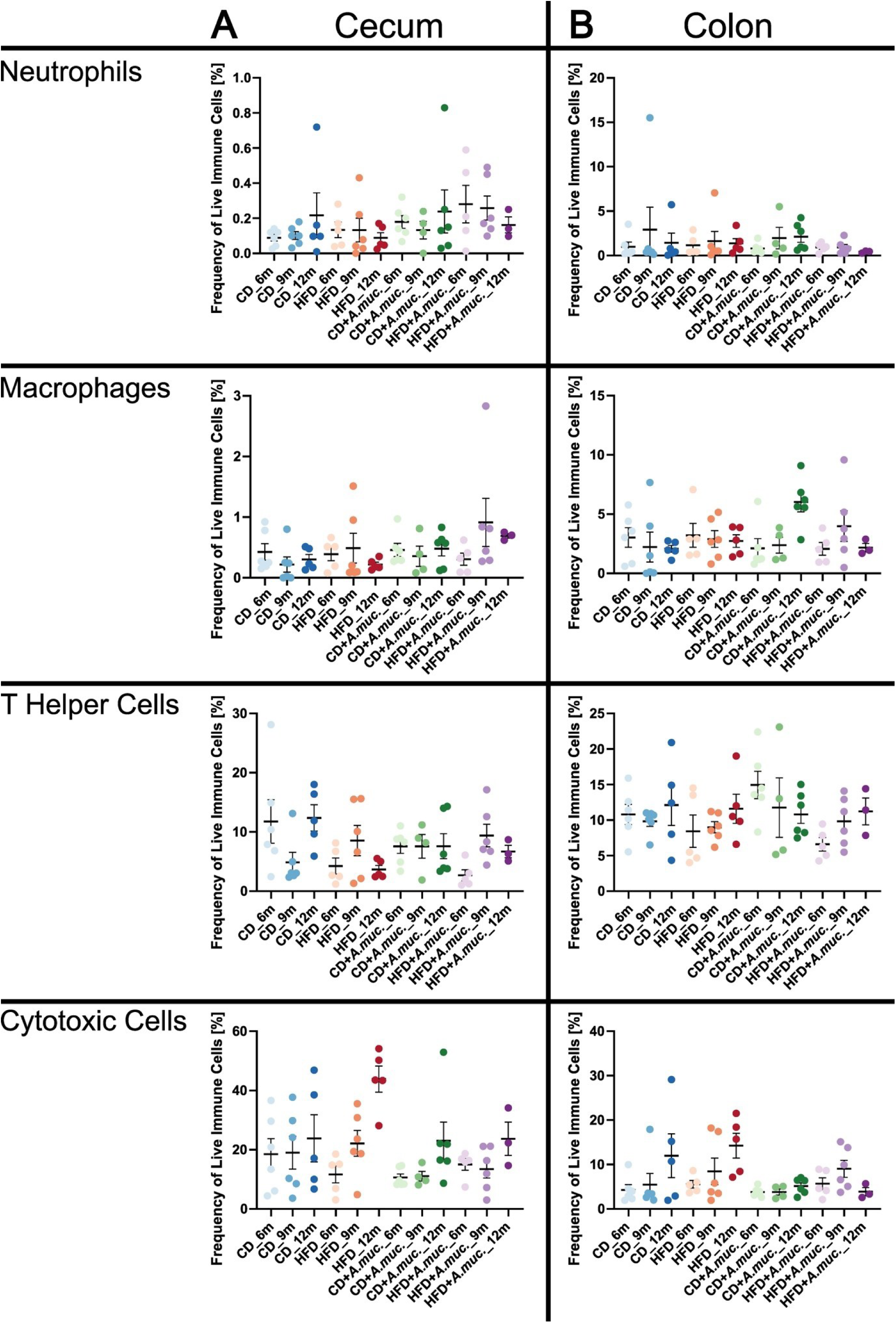
Assessment of immune phenotype in the cecum and colon did not show any dietary or treatment-related tendency. Frequency of live immune cells was assessed via Flow Cytometry. (A) In the cecum and (B) in the colon, there was no dietary or treatment related infiltration of immune cells; n(CD_6m) =6, n(CD_9m) =6, n(CD_12m) =5, n(HFD_6m) =5, n(HFD_9m) =6, n(HFD_12m) =3, n(CD_6m+Akk) =6, n(CD_9m+Akk) =4, n(CD*+A. muc.*_12m) =6, n(HFD*+A. muc.*_6m) =5, n(HFD*+A. muc.*_9m) =6, n(HFD*+A. muc.*_12m) =3; Graphs are depicted as Mean ± SEM.

